# Hepatic mitochondrial NAD^+^ import modulates aging-associated MASLD susceptibility

**DOI:** 10.64898/2026.12.11.773321

**Authors:** Lei Xiong, Mohammad Nazmul Hasan, Yanhong Du, Huaiwen Wang, Lijie Gu, Deepa Sathyaseelan, Ying Ann Chiao, Arlan Richardson, Tiangang Li

## Abstract

Aging is associated with higher incidence of severe metabolic dysfunction-associated steatotic liver disease (MASLD). However, the molecular mechanisms underlying aging-dependent MASLD susceptibility remains incompletely understood. Systemic declines in nicotinamide adenine dinucleotide (NAD^+^) have been causally implicated in pathological conditions associated with aging and metabolic dysregulation, but the tissue-specific and sub-cellular compartmental actions of NAD^+^ are still poorly defined. Here we show that aged mice exhibit hepatic metabolic maladaptation and rapidly develop profound MASLD and lipotoxicity upon short-term Western diet (WD) challenge while young adult mice are largely resistant under the same condition. By analyzing the hepatic metabolomics signatures, we identify liver NAD^+^ deficiency as a unique feature that preferentially develops in the aged mouse livers. At the molecular level, reduced SLC25A51 limits mitochondrial NAD^+^ import, which impairs fatty acid oxidation and mitochondrial respiration capacity. Importantly, the rapid and profound hepatic steatosis development in young adult mice driven by liver SLC25A51 knockdown phenocopies heightened MASLD and lipotoxicity susceptibility in aged mice and is not responsive to NAD^+^ precursor nicotinamide riboside (NR) supplementation. Furthermore, liver SLC25A51 overexpression is sufficient to significantly attenuate MASLD in young adult and aged mice without exogenous NR supplementation. Together, our findings demonstrate that mitochondrial NAD^+^ import plays an important role in hepatic metabolic adaptation and aging-associated MASLD susceptibility, highlighting sub-cellular NAD^+^ compartmentalization as a key determinant of liver health and disease pathogenesis.

**Significance Statement:** NAD^+^ deficiency is frequently associated with aging and metabolic dysregulation-associated disorders. Studies of various disease models show that boosting systemic and cellular NAD^+^ level provides various health benefits via targeting enzymes and pathways located in the nuclear, cytosolic and mitochondrial compartments. This study demonstrates that mitochondrial NAD^+^ import is a key determinant in support of hepatocellular lipid catabolism and is required for the anti-steatosis effect of NAD^+^ precursors. Downregulation of the mitochondrial NAD^+^ importer increases the susceptibility to developing fatty liver disease in aged mice. These findings highlight the importance of subcellular NAD^+^ compartmentalization in support of hepatic metabolic flexibility.

## Introduction

Metabolic dysfunction-associated steatotic liver disease (MASLD) is the most prevalent chronic liver disease worldwide (1). While obesity and insulin resistance are recognized among the common causes of MASLD (1), individual susceptibility is often modified by genetic and environmental factors. Epidemiology studies show that the prevalence of MASLD gradually increases with age and peaks among middle aged adults between 45-60 years (2, 3). Although MASLD prevalence does not further increase in the older age groups (>60 years), the elderly MASLD patients are consistently found to have more severe liver inflammation and injury that cannot often be satisfactorily explained by other common comorbidities that also exist in younger adult patients (4–7). Instead, it is generally hypothesized that as people age, their liver becomes less adaptable than younger adults to the same metabolic stressors, causing aged hepatocytes to be prone to lipid accumulation and organelle dysfunction (6). Prior studies have reported that aged hepatocytes exhibit many hallmarks of aging, including cellular senescence, epigenetic alteration, mitochondrial dysfunction, etc. in the aging livers (8–10), which can synergize with common metabolic stressors to drive severe MASLD development.

NAD^+^ is predominantly synthesized via the salvage pathway and acts as an essential redox cofactor in mammalian cells (11). NAD^+^ homeostasis is disrupted under metabolic diseases and aging in humans (12). The various health benefits of boosting the systemic availability and total cellular NAD^+^ pool to support energy metabolism, Sirtuin function, genetic stability, etc. have been well documented (12, 13). In contrast, the subcellular compartment-specific effects of NAD^+^ pool have not been sufficiently characterized, partially due to a lack of research tools to modulate cellular NAD^+^ in a compartment-selective manner. The recent discovery of SLC25A51 as the primary mammalian mitochondrial NAD^+^ importer makes it possible to selectively manipulate mitochondrial NAD^+^ pool (14–16), which has subsequently been shown to be critically implicated in cancer biology (17, 18) and vascular function (19). Hepatic SLC25A51 has been reported to be a fasting induced gene supporting the physiological fed-fasting metabolic transition (20). Furthermore, whole body SLC25A51 haploinsufficiency in mice delays liver regeneration, a process with high hepatic metabolic demand (21). These emerging studies suggest that SLC25A51-mediated mitochondrial NAD^+^ import can act as a determinant of hepatic catabolic capacity. However, the role of SLC25A51 in MASLD has not been defined to date.

By analyzing the hepatic metabolic signatures in response to Western diet (WD) challenge, we identified liver NAD^+^ deficiency as a unique feature that preferentially developed in the aged mouse livers but not young adult mouse livers. At the molecular level, we identified reduced SLC25A51 expression underlies impaired mitochondrial NAD^+^ import in aged mouse livers. Importantly, the rapid and profound hepatic steatosis development in young adult mice driven by liver SLC25A51 knockdown phenocopies heightened MASLD susceptibility in aged mice and is not responsive to supplementation of NAD^+^ precursor nicotinamide riboside (NR), suggesting that mitochondrial NAD^+^ import plays a key role in supporting hepatic metabolic adaptation to protect against MASLD during obesity and insulin resistance.

## Result

### Aged mice develop more severe liver inflammation than young adult mice independent of the degree of obesity or hepatic steatosis

To determine if we can use young adult mice and aged mice to model the increased MASLD severity observed in human elderly patients, we fed WD to 12 weeks old (termed “Y” for young adult mice) and 72 weeks old (term “A” for aged mice) male C57BL/6J mice. While aged mice had higher initial body weight, both young and aged mice reached similar body weight after 16 weeks of WD feeding (**Figure 1A**). Both young adult mice and aged mice developed profound hepatic steatosis after 16-week WD feeding (**Figure 1B-C**). Nevertheless, aged mice showed significantly higher inflammatory infiltration as evidenced by higher number of F4/80 positive crown structures (**Figure 1D-E)** and elevated inflammatory cytokine and chemokine expression (**Figure 1F**). We did not detect appreciable steatosis in chow-fed aged mice compared to young adult mice (**Figure 1B-C**). These findings are generally consistent with epidemiologic data that old age alone does not cause clinically significant MASLD but can act as a modifier of disease severity in the presence of common metabolic comorbidities (5–7).

**Figure 1.**
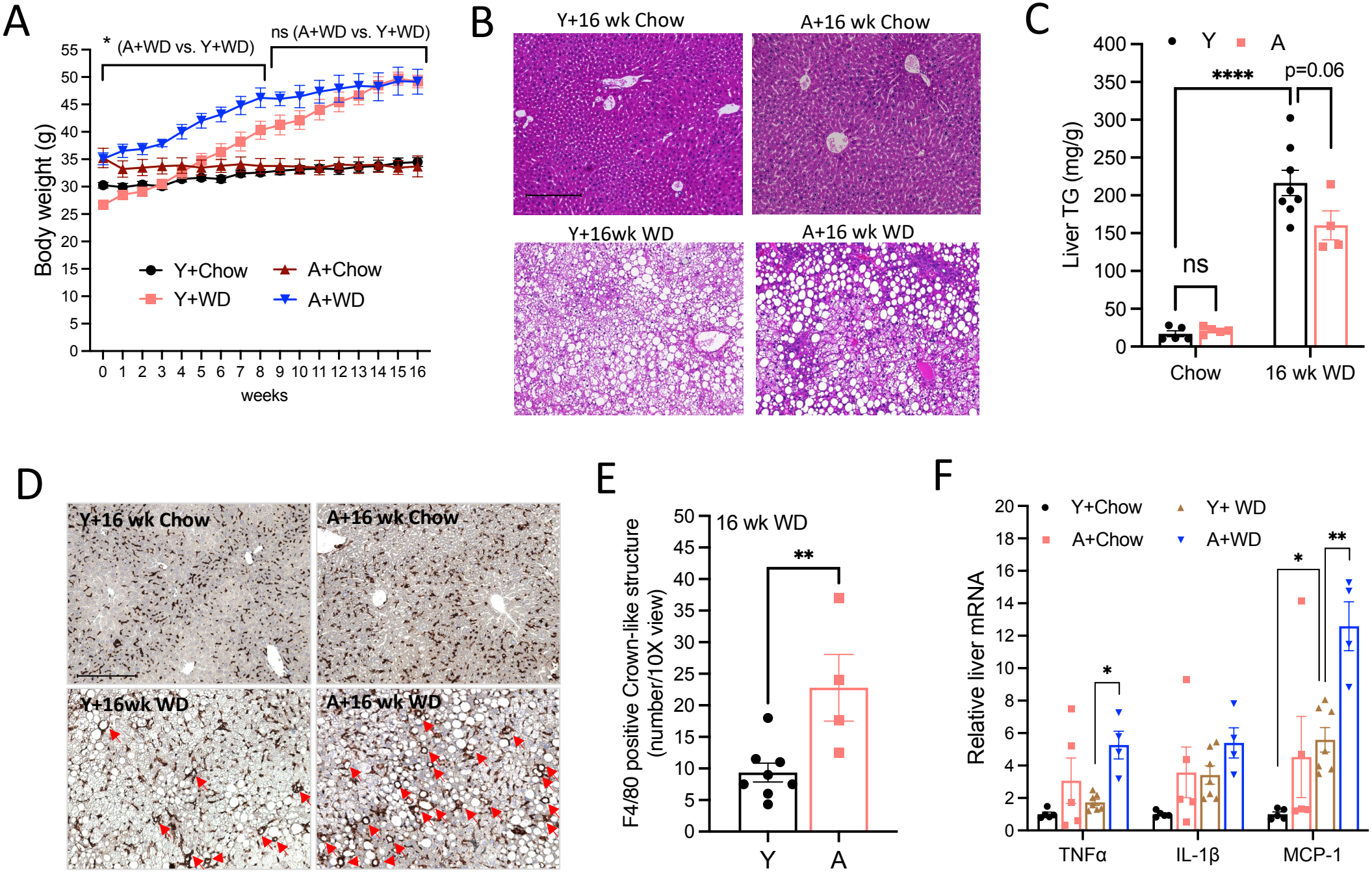
Aged mice develop heightened liver inflammation than young adult mice upon 16 weeks WD feeding. Male C57BL/6J mice at 12 weeks of age (Y) and 72 weeks of age (A) were fed chow or Western diet (WD) for 16 weeks. Mice were fasted for 6 hours before tissue collection. **A.** Body weight. **B.** Representative images of liver H&E stain. Scale bar = 250 μm. **C.** Liver triglycerides (TG). **D.** F4/80 immunohistochemistry stain. Scale bar = 250 μm. **E.** Quantification of F4/80 positive crown-like structures. **F.** Liver mRNA expression. All results are expressed as mean ± SEM. n=4-8. Unpaired student t-test for A and E. Two-way ANOVA for C and F. A p < 0.05 was considered statistically significant. “*”, <0.05; “**”, <0.01; “***”, <0.001; “****” <0.0001. ns. Not significant.

### Aged mouse livers show impaired metabolic adaptation to WD challenge accompanied by liver NAD^+^ deficiency

More severe inflammation in 16-week WD-fed aged mice was not associated with a higher degree of obesity or steatosis, which implies that hepatocyte intrinsic defects may cause aged livers to be prone to inflammation. We reason that study of early hepatic metabolic responses to WD challenge may help identify the causal mechanisms that lead to severe MASLD in aged mice at a later stage. Interestingly, upon only 4 weeks WD challenge the aged mice rapidly developed advanced steatosis while young adult mice were largely resistant at this stage (**Figure 2A-C**). Steatosis in aged mice correlated with higher hepatic lipogenic gene expression but not higher liver cytokine expression or blood transaminases compared to young adult mice **(Supplementary Figure 1A-C**). Furthermore, fat mass was similar between young adult and aged mice after 4 weeks WD (**Supplementary Figure 1D**), which cannot explain the rapid development of hepatic steatosis in aged mice.

**Figure 2.**
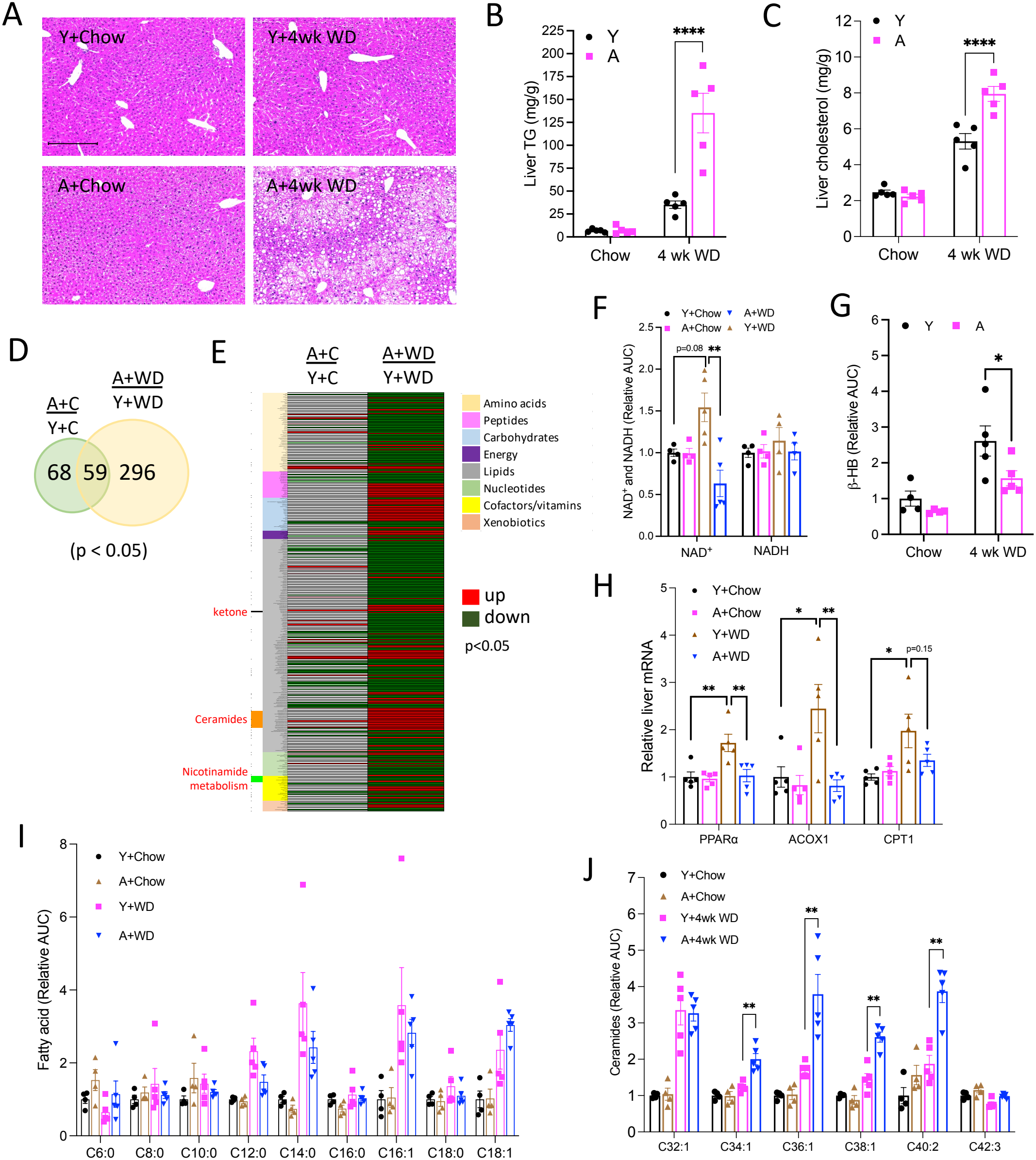
Aged mice are prone to developing profound steatosis upon 4 weeks WD feeding. Male C57BL/6J mice at 12 weeks of age (Y) and 72 weeks of age (A) were fed chow or Western diet (WD) for 4 weeks. Mice were fasted for 6 hours before tissue collection. **A.** Representative images of liver H&E stain. Scale bar = 250 μm. **B.** Liver triglycerides (TG). **C.** Liver total cholesterol. **D-G.** Liver metabolomics analysis of Y and A mice on chow or WD for 4 weeks. **D.** Venn diagram. Significantly altered number of metabolites between Y and A groups on chow (C) or WD. **E.** Heatmap of 355 significantly altered metabolites in major metabolic pathways between Y and A groups on WD. **F-G.** Metabolomics detection of liver metabolites. β-HB: β-hydroxybutyrate. **H.** Liver mRNA expression. **I-J.** Metabolomics detection of liver metabolites. All results are expressed as mean ± SEM. n=4-5. Two-way ANOVA was used. A p < 0.05 was considered statistically significant. “*”, <0.05; “**”, <0.01; “***”, <0.001; “****” <0.0001.

We next used global metabolomics analysis to determine how the livers of young adult mice and aged mice may differentially respond to 4 weeks WD challenge. Metabolomics detected over 900 metabolites assigned to 7 major metabolic pathways (amino acids, carbohydrate, energy, lipids, nucleotide, cofactors, xenobiotics). While the young adult and aged mice shared some commonly regulated metabolites in these pathways, we identified 296 metabolites that were significantly different between the young adult mice and aged mice in response to WD challenge (**Figure 2D-E, Supplementary Figure 2A-C**), reflecting differential metabolic responses of young adult and aged mice. Further analysis of this set of metabolites revealed that nicotinamide metabolism was a significantly downregulated pathway in WD-fed aged mice (**Figure 2E**). In response to WD challenge, liver NAD^+^ was slightly upregulated in young adult livers but was downregulated in aged mouse livers, and hepatic NADH was similar among all groups (**Figure 2F**), resulting in a redox change that does not favor fatty acid oxidation in aged mouse livers. This is supported by lower liver β-hydroxybutyrate (β-HB), a marker for fatty acid oxidation, and lower fatty acid oxidation gene expression in aged mice than young adult mice (**Figure 2G-H**). Profound hepatic steatosis and lower fatty acid oxidation did not correlate with higher free fatty acids in aged mice (**Figure 2I**). Instead, hepatic long-chain ceramides were higher in aged mice upon WD feeding (**Figure 2J**), suggesting that fatty acids were diverted to synthesis of lipotoxic lipids in aged mice. These findings suggest that loss of metabolic resilience and developing profound steatosis and lipotoxicity at an early stage may contribute to heightened hepatic inflammation in aged mice after 16 weeks WD feeding.

### Aged mice show downregulation of liver mitochondrial NAD^+^ importer SLC25A51

Examining hepatic NAD^+^ synthesis intermediates revealed that endogenous nicotinamide riboside (NR) and nicotinamide mononucleotide (NMN), but not tryptophan and nicotinic acid (NA), were significantly lower in WD-fed aged mice than young adult mice (**Supplementary Figure 3A-B**), implying that the salvage pathway, the major NAD^+^ producing pathway, may be downregulated in aged mouse livers. Except slightly altered SIRT1 and SIRT6, most of the other NAD^+^ synthesis or consuming genes involved in the salvage pathway did not show significantly different expression between the aged mice and young adult mice (**Supplementary Figure 3C-D**). In contrast, we found that liver SLC25A51, the major mitochondrial NAD^+^ importer, was downregulated in aged mice (**Figure 3A-C**) (14–16). Consistently, NAD^+^ and NADH in isolated liver mitochondria from aged livers are lower than young adult mouse livers (**Figure 3D-E**). Cultured cells depleted of SLC25A51 had markedly reduced mitochondrial NAD^+^ and showed impaired respiration (14–16). We found that knockdown of SLC25A51 in cultured mouse liver AML12 cells significantly lowered mitochondrial OCR, decreased cellular ATP content, and promoted lipid droplet formation without affecting mitochondrial abundance (**Supplementary Figure 4A-G**). These findings led us to further examine the impact of liver SLC25A51 downregulation in age-associated MASLD in vivo.

**Figure 3.**
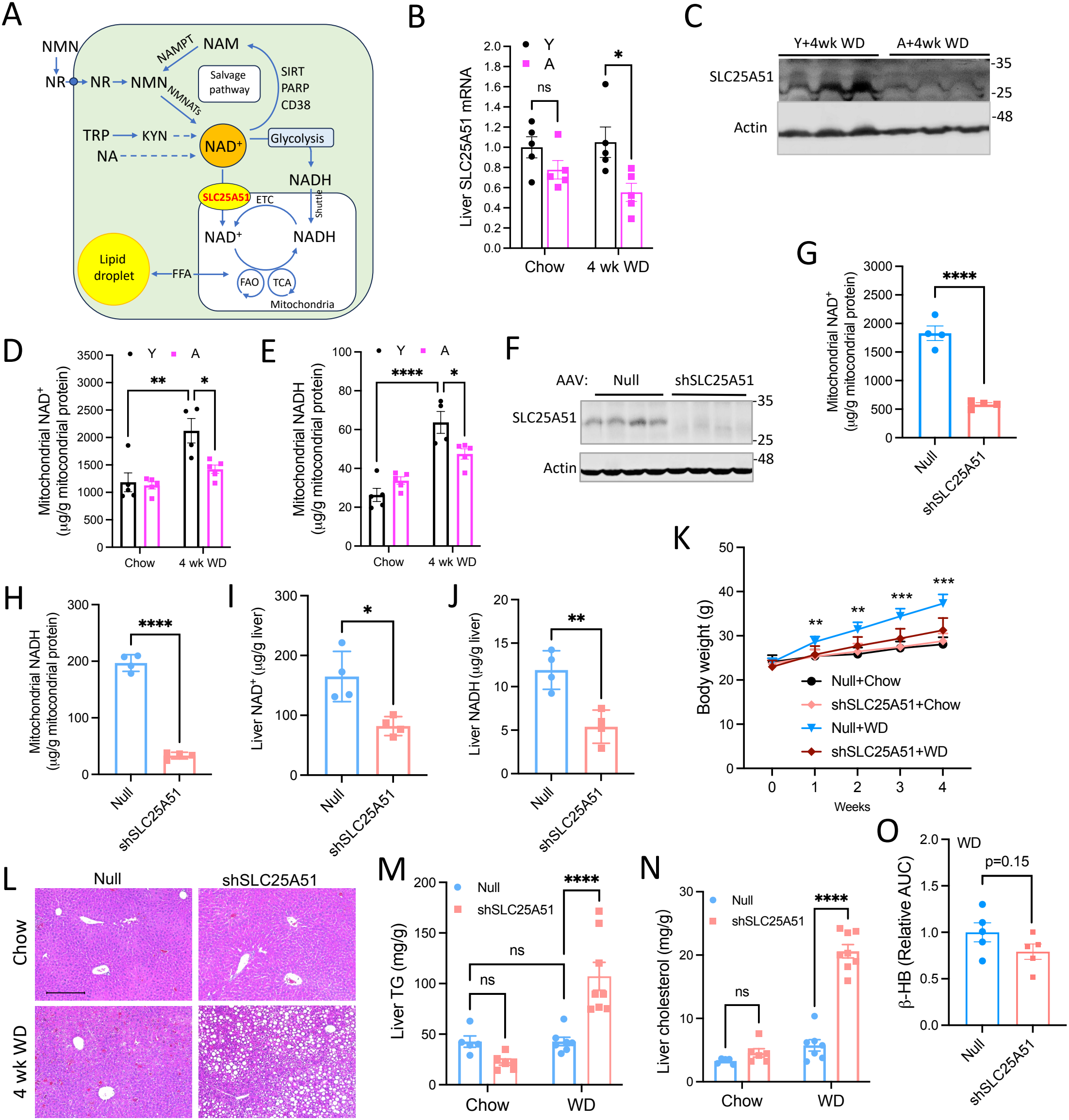
Downregulation of liver SLC25A51 impairs mitochondrial NAD^+^ import and promotes hepatic steatosis upon WD feeding. A-E. Male C57BL/6J mice at 12 weeks of age (Y) and 72 weeks of age (A) were fed chow or Western diet (WD) for 4 weeks. Mice were fasted for 6 hours before tissue collection. n=4-5. **A.** Illustration of major cellular NAD metabolic pathways. **B.** Liver SLC25A51 mRNA. **C.** Western blot. Liver SLC25A51 protein. **D-E.** LC-MS measurement of NAD^+^ and NADH in isolated liver mitochondria. **F-J.** Male C57BL/6J mice at 10 weeks of age were injected with AAV-Null or AAV-shSLC25A51 via tail vein. Mice were maintained on chow diet for 2 weeks and tissues were collected after 6 h fasting. n=4. **F.** Liver SLC25A51 protein. **G-H.** LC-MS: NAD^+^ and NADH in isolated liver mitochondria (normalized to mitochondrial protein). **I-J.** LC-MS: NAD^+^ and NADH in total liver lysates (normalized to liver weight). **K-O.** Male C57BL/6J mice at 10 weeks of age were injected with AAV-Null or AAV-shSLC25A51 via tail vein. One week later, mice were fed chow or WD for 4 weeks and tissues were collected after 6 h fasting. n=5-8. **K.** Body weight. **L.** Representative images of liver H&E stain. Scale bar = 250 μm. **M.** Liver triglycerides (TG). **N.** Liver total cholesterol. **O.** Metabolomics detection of liver β-hydroxybutyrate (β-HB). All results are expressed as mean ± SEM. n=4-5. Unpaired t-test for G, H, I, J,O. Two-way ANOVA for B, D, E, K, M, N. A p < 0.05 was considered statistically significant. “*”, <0.05; “**”, <0.01; “***”, <0.001; “****” <0.0001. ns. Not significant.

### Liver SLC25A51 deficiency increases MASLD susceptibility in young adult mice

We first knocked down liver SLC25A51 in young adult mice by AAV-shSLC25A51 (**Figure 3F**). We confirmed that knockdown of liver SLC25A51 reduced NAD^+^ by ∼70% in freshly isolated liver mitochondria (**Figure 3G**). A deficiency of mitochondrial NAD^+^ also caused lower mitochondrial NADH in mouse livers (**Figure 3H**). Interestingly, impaired mitochondrial NAD^+^ caused a significant reduction of total liver NAD^+^ and NADH (**Figure 3I-J**). We next fed liver SLC25A51 deficient mice and controls a chow or WD for 4 weeks and found liver SLC25A51 deficient mice on WD showed slightly lower weight gain and adiposity (**Figure 3K, Supplementary Figure 5A**) but developed profound hepatic steatosis that was essentially absent in WD-fed control mice (**Figure 3L-N, Supplementary Figure 5B-C**). Liver SLC25A51 deficient mice also showed mildly elevated transaminases (**Supplementary Figure 5D-E**). Blood free fatty acids and glucose were not elevated in liver SLC25A51 deficient mice (**Supplementary Figure 5F-G**).

Unbiased liver metabolomics analysis of the SLC25A51 deficient mice and controls identified 102 metabolites that were significantly altered in both SLC25A51-deficient mice (vs AAV-Null controls) and aged mice (vs. young adult mice) on 4 weeks WD (**Supplementary Figure 6A-B**). Most of these metabolites showed same direction of alteration and among them the major over-represented pathways include downregulated nicotinamide metabolism pathway (**Supplementary Figure 6B**). Interestingly, SLC25A51 knockdown caused a reduction in not only liver total NAD^+^ but also the salvage pathway intermediates (**Supplementary Figure 6C).** Furthermore, SLC25A51-deficient mice showed lower fatty acid oxidation marker β-HB (**Figure 3O**) and higher ceramides (**Supplementary Figure 6D)**. These results show that liver SLC25A51 deficiency leads to hepatic phenotypic and metabolic changes that are also observed in aged mice fed WD.

### The anti-steatosis effect of NR is blunted in liver SLC25A51 deficient mice

Dietary NR supplementation has been shown to increase hepatic and extrahepatic NAD^+^ pool and reduce obesity, insulin resistance, and hepatic steatosis in mice (22). We found that NR supplementation to aged mice fed 4 weeks WD did not lower obesity but reduced fasting glucose (**Figure 4A-B**). NR supplementation also reduced hepatic TG by ∼50%, although apparent hepatic steatosis still remained after treatment (**Figure 4C-D**). Interestingly, although liver SLC25A51 deficient young adult mice fed 4 weeks WD developed similar degree of steatosis as aged mice, NR supplementation did not decrease body weight, adiposity or steatosis in these mice (**Figure 4E-I**). In contrast, NR supplementation still lowered blood glucose and fatty acids in liver SLC25A51 deficient young adult mice (**Figure 4J-K**). These results suggest that mitochondrial NAD^+^ import is a key determinant of hepatic metabolic adaptation that prevents lipid accumulation.

**Figure 4.**
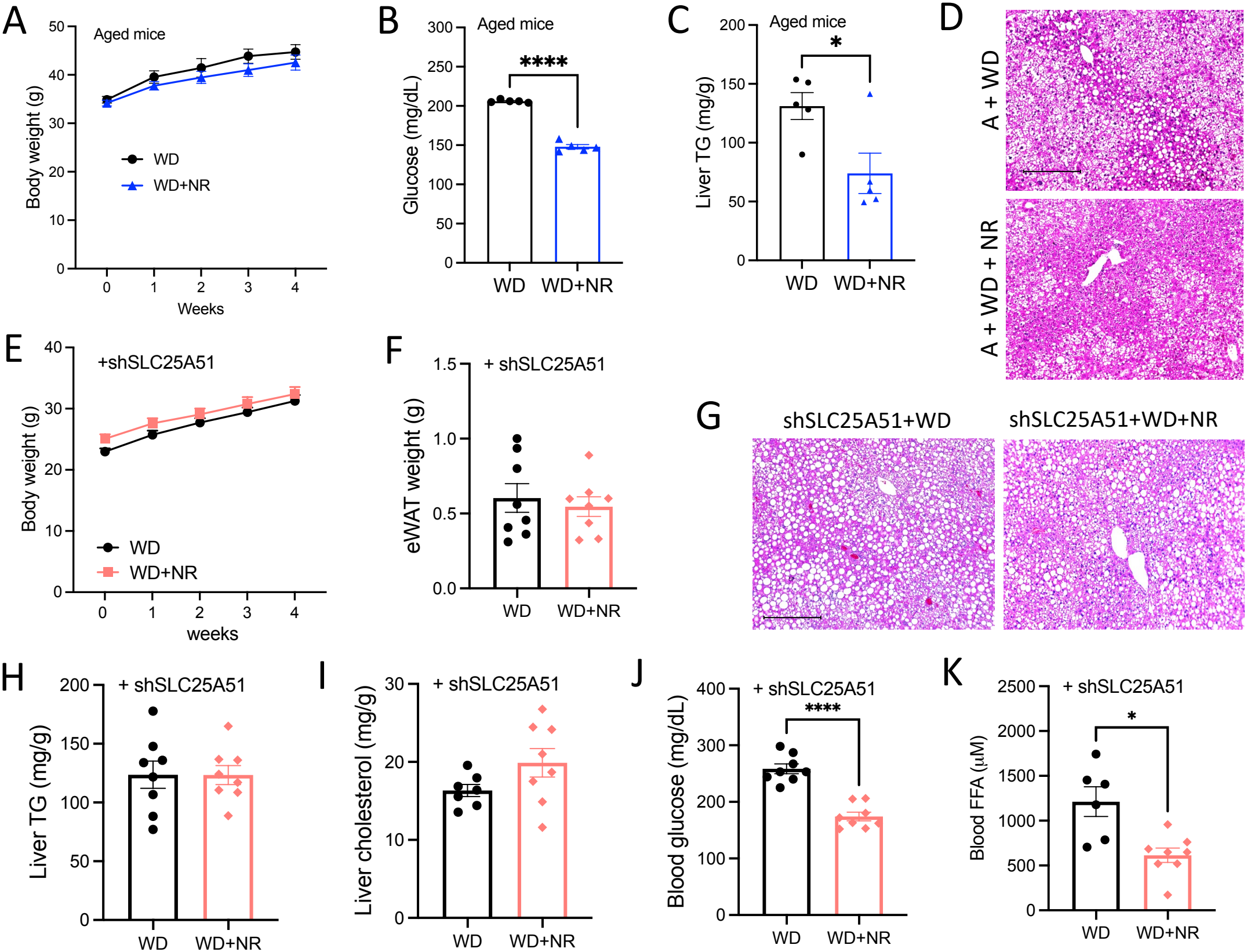
Liver SLC25A51 is required for dietary NR to reduce hepatic steatosis in mice. A-D. Male 72 weeks old C57BL/6J mice were fed WD or WD supplemented with NR (∼400 mg/kg/day intake) for 4 weeks. Mice were fasted for 6 hours and tissues were collected for analysis. n=5. **A.** Body weight. **B.** Blood glucose after 6 hour fast. **C.** Liver triglycerides (TG). **D.** Representative images of liver H&E stain. Scale bar = 250 μm. **E-K.** Male C57BL/6J mice at 10 weeks of age were injected with AAV-shSLC25A51 via tail vein. One week later, mice were fed WD or WD supplemented with NR (∼400 mg/kg/day intake) for 4 weeks and tissues were collected after 6 h fasting. The shSLC25A51+WD mice are the same as the mice shown in Figure 3J. Body weight, eWAT and glucose data were reused. Liver TG and cholesterol and blood FFA were re-measured. n=6-8. **E.** Body weight. **F.** Epidydimal white adipose tissue (eWAT) weight. **G.** Representative images of liver H&E stain. Scale bar = 250 μm. **H-I.** Liver triglycerides (TG) and total cholesterol. **J.** Blood glucose after 6 hours fast. **K.** Blood free fatty acid after 6 hours fast. All results are expressed as mean ± SEM. Unpaired t-test was used. A p < 0.05 was considered statistically significant. “*”, <0.05; “****” <0.0001.

### The hepatic metabolic impact of SCL25A51 is independent of mitochondrial *Nnt* genotype

C57BL/6J mice used in our study are known to express a mutant form of the mitochondrial *Nnt* gene, which encodes mitochondrial membrane bound nicotinamide nucleotide transhydrogenase (NNT) that converts NADH to NAD^+^ (23). While theoretically mutation of the *Nnt* gene may lower mitochondrial NAD^+^, the C57BL/6J strain did not show lower mitochondrial NAD^+^ or NADH abundance compared to the WT *Nnt* C57BL/6 strain (24). C57BL/6J strain showed modestly decreased mitochondrial GSH/GSSG ratio (24). However, subsequent studies showed that a lack of functional NNT in the C57BL/6J strain did not contribute significantly to the susceptibility to glucose intolerance and likely had only a minor role in diet-induced obesity (25–27). We found that aged C57BL/6N mice, a C57BL/6 strain that expresses wild type NNT, also showed reduced liver SLC25A51 expression and developed profound steatosis upon 4 weeks WD feeding compared to young adult C57BL/6N mice (**Supplementary Figure 7A-D**). Knockdown of SLC25A51 in young adult C57BL/6N mice also promoted hepatic steatosis upon 4 weeks WD feeding (**Supplementary Figure 7A-D**). These findings demonstrate a robust and impact of hepatic SLC25A51 function on MASLD susceptibility regardless of *Nnt* genotype.

### Restoring hepatic SLC25A51 expression prevents steatosis without exogenous NR supplementation

We next overexpressed SLC25A51 in young adult mice with hepatocyte-specific AAV-TBG-SLC25A51 (**Figure 5A, Supplementary Figure 8A**). When fed a WD for 8 weeks (Duration needed for young adult mice to develop hepatic steatosis), hepatic SLC25A51 overexpressing mice and controls showed similar weight gain and adiposity (**Fig 5B, Supplementary Figure 8B**), but hepatic SLC25A51 overexpressing mice showed significantly reduced steatosis (**Figure 5C-E, Supplementary Figure 8C**). Blood transaminases and liver cytokine expression were also lower in WD-fed hepatic SLC25A51 overexpressing young adult mice (**Figure 5F-G, Supplementary Figure 8D**). Increased hepatic SLC25A51 expression also reduced hepatic mRNA of lipogenic genes and fatty acid oxidation genes (**Supplementary Figure 8E-F**), possibly reflecting significantly reduced hepatic fat accumulation. Similarly, increasing hepatic SLC25A51 expression in aged mice decreased hepatic steatosis without affecting body weight or adiposity (**Fig 5H-L**). These results suggest that increasing hepatic SLC25A51 expression was sufficient to decrease hepatic steatosis in mice without boosting overall NAD^+^ synthesis via NR supplementation, supporting an important role of sub-cellular NAD^+^ compartmentalization in supporting hepatic metabolic flexibility.

**Figure 5.**
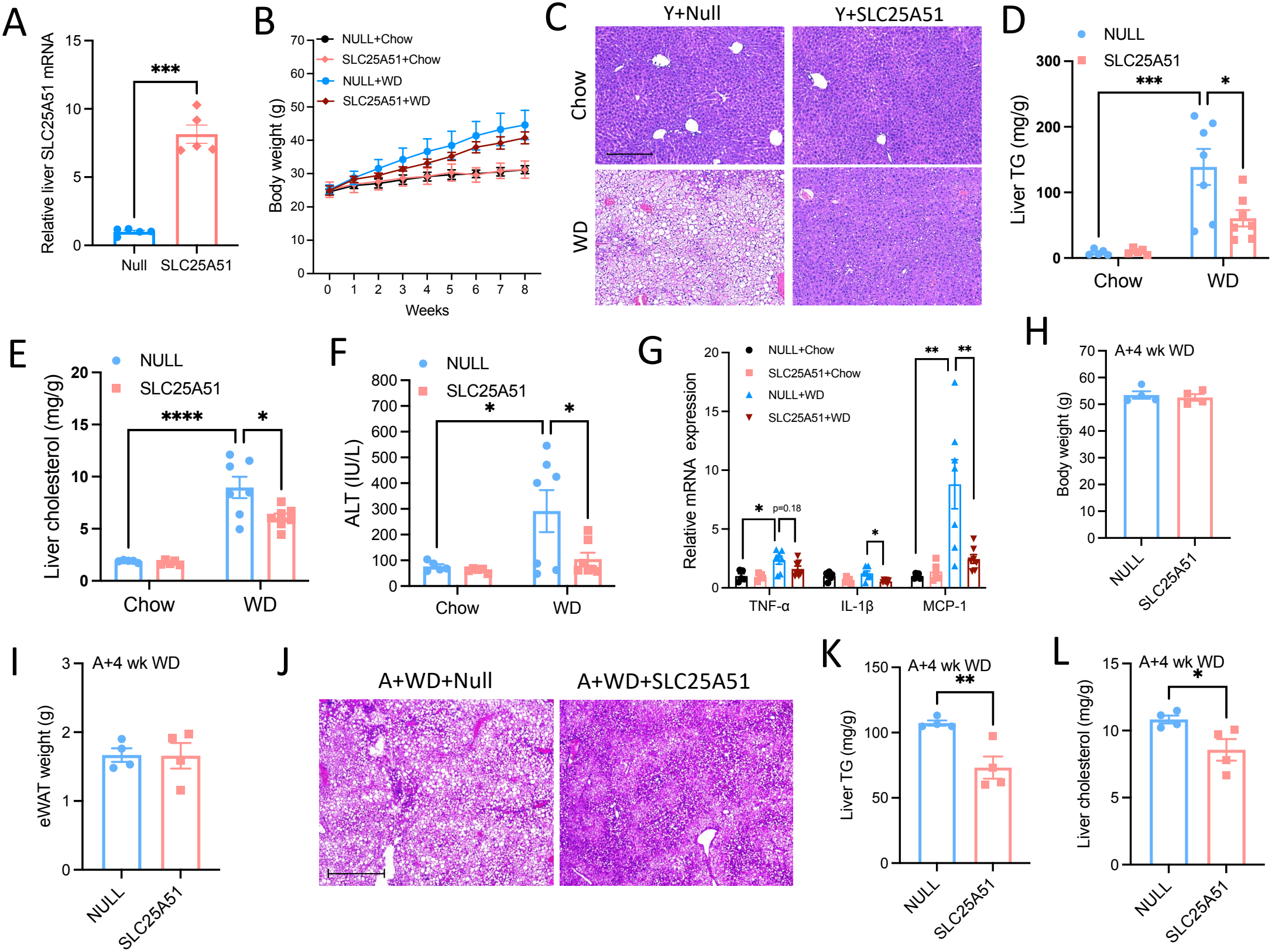
Hepatocyte SLC25A51 overexpression attenuates liver steatosis in young and aged mice. A-G. Male 10 weeks old C57BL/6J mice were injected with AAV-TBG-Null or AAV-TBG-SLC25A51 via tail vein. One week later, mice were fed chow or WD for 8 weeks. Mice were fasted for 6 hours before tissue collection. n=5-7. **A.** Liver SLC25A51 mRNA. **B.** Body weight. **C.** Representative images of liver H&E stain. Scale bar = 250 μm. **D.** Liver triglycerides (TG). **E.** Liver total cholesterol. **F.** Blood alanine aminotransferase (ALT). **G.** Liver mRNA expression. **H-L.** Male 72 weeks old C57BL/6J mice were injected with AAV-TBG-Null or AAV-TBG-SLC25A51 via tail vein. One week later, mice were fed WD for 4 weeks. Mice were fasted for 6 hours before tissue collection. n=4. **H.** Body weight. **I.** Epidydimal white adipose tissue (eWAT) weight. **J.** Representative images of liver H&E stain. Scale bar = 600 μm. **K.** Liver triglycerides (TG). **L.** Liver total cholesterol. All results are expressed as mean ± SEM. Two-way ANOVA was used for B, D, E, F, G. Unpaired t-test was used for A, H, I, K, L. A p < 0.05 was considered statistically significant. “*”, <0.05; “**”, <0.01; “***”, <0.001.

## Discussion

Aging-associated susceptibility to severe MASLD is a manifestation of hepatic and extrahepatic defects that are incompletely defined. In this study, we show that chronic (16 weeks) WD challenge to aged mice results in heightened hepatic inflammation that does not correlate with worsened obesity or hepatic steatosis compared to young adult mice. Instead, aged mice exhibit hepatic metabolic maladaptation and rapidly develop profound hepatic steatosis after only 4 weeks of WD challenge. In response to excessive hepatic lipid influx, young adult mouse livers show upregulated hepatic fatty acid oxidation and minimal hepatic steatosis. In contrast, aged mouse livers do not exhibit such responses but show a rise of ceramides, suggesting that excessive fatty acids are preferentially channeled to synthesis of triglyceride and lipotoxic lipid species that are known to promote liver injury and inflammation (28). Therefore, this early metabolic maladaptation preferentially affecting the aged mice exacerbates the exposure to lipotoxicity and inflammation, which may synergize with other aging-associated risk factors to promote organelle dysfunction and cellular injury. These findings are consistent with the broader hypothesis that intrinsic hepatic metabolic maladaptation underlies higher susceptibility to MASLD in the elderly population (3, 6).

A decline of circulating and tissue NAD^+^ in aging has been linked to development and progression of many metabolic and inflammatory diseases, including cardiovascular diseases, diabetes, and MASLD (29, 30). Exogenous supplementation of NAD^+^ precursor NR has been reported to attenuate high fat diet-induced obesity, insulin resistance, and hepatic steatosis in mice (22). It has also been shown that inhibition of the major NAD^+^ consuming pathways boosts cellular NAD^+^ availability, leading to improved metabolic health (31, 32), while deletion of liver nicotinamide riboside kinase 1 (NRK1) impairs mitochondrial function and promotes high fat diet-induced hepatic steatosis (33). These studies suggest that changes of endogenous NAD^+^ metabolism can also significantly impact cellular organelle function and metabolic activity. Our study here provides new lines of evidence that mitochondrial NAD^+^ import is a key determinant of hepatic metabolic adaptation, and its impairment may contribute to age-dependent susceptibility to MASLD. In comparison, prior studies have shown that hepatic deletion of nicotinamide phosphoribosyltransferase (NAMPT) or nicotinamide nucleotide adenylyltransferase 1 (NMNAT1) in the NAD^+^ salvage pathway does not worsen hepatic steatosis per se in mice (34–36). While a lack of hepatic NAMPT decreases liver total NAD^+^ by ∼50%, liver mitochondria generally maintain NAD^+^ level and show normal respiration in the absence of NAMPT (34).

Our findings provide no direct evidence that a decrease in mitochondrial NAD^+^ import merely causes a redistribution of NAD^+^ to other subcellular compartments because total liver NAD^+^ in the SLC25A51 knockdown mouse livers is decreased significantly rather than maintained. This suggests that in liver in vivo, the mitochondrial NAD^+^ import activity may somehow influence total cellular NAD^+^ metabolism. In agreement, SLC25A51 knockdown is also associated with significantly lower level of the NAD^+^ salvage pathway intermediates NAM and NMN. A recent study in culture cells shows that mitochondrial NAD^+^ pool is critically connected with the NAD^+^ homeostasis in other subcellular compartments (37). Furthermore, the rapid development of steatosis in SLC25A51 deficient livers also implies that the nuclear NAD^+^ pool and signaling, such as SIRT1-mediated transcriptional stimulation of lipid catabolic genes, is not sufficient to compensate for the metabolic maladaptation caused by impaired mitochondrial NAD^+^ import. Along the same line, it is somewhat unexpected that the rapidly developed hepatic steatosis upon WD feeding in liver SLC25A51 knockdown mice is not attenuated with NR supplementation. WD-fed liver SLC25A51 knockdown mice treated with NR show decreased fasting glucose and circulating fatty acids, suggesting that extrahepatic effects of NR supplementation (i.e. insulin sensitization) are likely not affected by the lack of liver SLC25A51. Results from this set of studies suggest that mitochondrial NAD^+^ import is a key determinant of both hepatic metabolic resilience and the therapeutic benefit of NAD^+^ precursors against steatosis.

The role of NAD^+^ in support of mitochondrial energy metabolism has been well documented (12, 29). Mitochondrial NAD^+^ supports fatty acid oxidation, TCA cycle and oxidative phosphorylation for ATP production as a redox cofactor. In addition, NAD^+^ activation of SIRT3 activity promotes mitochondrial protein deacetylation, which enhances the activity of mitochondrial enzymes that mediate fatty acid oxidation and respiration and reduce oxidative stress. In line with this, we found that liver SLC25A51 deficient mice showed lower level of fatty acid oxidation marker β-HB, and SLC25A51 deficient AML12 cells showed reduced mitochondrial respiration and ATP content. It has been shown that cells do not tolerate a selective depletion of mitochondrial pool while a decrease of NAD^+^ pool in other cellular compartments can be well tolerated with mild impact on overall cellular health (37). Therefore, SLC25A51 deficiency may directly contribute to hepatocellular injury in the context of metabolic and lipotoxic stress. The critical role of SLC25A51 in support of cellular resilience to stressors may also be leveraged for enhancing anti-cancer therapeutics (18, 38).

While the metabolic benefits of boosting NAD^+^ pool are relatively robust in preclinical experimental models (22, 39), early clinical trials report modest benefits of NAD^+^ precursors in MASLD human patients (40, 41). Here we show that hepatic overexpression of SLC25A51 significantly reduces hepatic steatosis in young adult mice and aged mice. Since this benefit is observed without the need of boosting the total NAD^+^ pool with NR supplementation, this result also implies that SLC25A51 may be a rate-limiting step for NAD^+^-dependent mitochondrial metabolic activity. In aged livers, reduced SLC25A51 expression may attenuate both mitochondrial metabolic capacity in response to metabolic stress and the therapeutic benefit of NR supplementation. Downregulation of SLC25A51 has also been reported in a few extrahepatic tissues and is involved in the disease pathogenesis (19, 42). Therefore, our study raises a question whether the therapeutic effect of NAD^+^ precursor supplementation could be synergistically enhanced with a combination of SLC25A51 induction in the liver and also extrahepatic tissues. Another area of important future research is gaining better understanding of how SLC25A51 is transcriptionally and post-transcriptionally regulated under physiology and diseases. In mouse livers, SLC25A51 mRNA expression is shown to be higher during fasting (20), but the underlying mechanisms are still not elucidated. Similarly, what causes SLC25A51 mRNA downregulation in aged mouse livers is also not known. Such mechanistic insights could help understand whether therapeutic interventions may be feasible to prevent SLC25A51 downregulation in diseases or induce SLC25A51 to enhance the therapeutic benefits of NAD^+^ precursor supplementation in humans.

## Materials and Methods

Reagents are listed in Supplementary Table 1. Details about standard experimental procedures have been reported in our previous publications and are only briefly described below (43–45).

### Mice and treatments

WT male C57BL/6J mice and WT male C57BL/6N mice were obtained from the Charles River Laboratories (Wilmington, MA). The standard chow diet was PicoLab Rodent Diet 20 (#5053, LabDiet, St. Louis, MO) containing 13 kcal% fat calories. Western diet (Cat. #: TD. 88137, Inotiv, Inc. Indianapolis, IN) contains 42% fat calories and 0.2% cholesterol. Mice were housed in micro-isolator cages with Biofresh performance bedding (Pelleted cellulose) under 7 am -7 pm light cycle and 7 pm -7 am dark cycle. AAV8-TBG-Null (AAV-Null) and AAV8-U6-SLC25A51-shRNA (AAV-shSLC25A51) vectors were purchased from Vector Biolabs Inc. (Malvern, PA). AAV8-TBG-SLC25A51 (expressing mouse SLC25A51) was purchased from Franklin Biolabs (King of Prussia, PA). AAV was injected via tail vein at a dose of 2X10^11^ GC/mouse. Nicotinamide riboside was mixed in WD to achieve ∼400 mg/kg/day dose based on 4 g daily food intake. Body composition was measured with EchoMRI (EchoMRI LLC, Houston, TX). Euthanasia was performed with isoflurane inhalation. All animal protocols were approved by the Institutional Animal Care and Use Committee at the University of Oklahoma Health Campus (protocol #22-072-EAFHI).

### Histological analysis

As described previously (43), liver tissues were fixed in 4% paraformaldehyde and paraffin embedded for Hematoxylin and Eosin (H&E) stain. For Immunohistochemistry stain of F4/80, liver sections were first deparaffinized and hydrated. Antigen retrieval was performed by boiling slides in citric acid buffer (10 mM citric acid, 0.05% Tween, pH 6.0) for 20 minutes. Slides were blocked with 5% normal goat serum + 3% BSA followed by overnight incubation with F4/80 antibody. Endogenous peroxidase activity was blocked by 0.3% hydrogen peroxide, and incubation with secondary antibody and HRP substrate was performed. Images were taken with a ThermoFisher EVOS M5000 Imaging System (Waltham, MA).

### Liver triglyceride and cholesterol measurement

Lipids were extracted from liver tissues with a mixture of chloroform:methanol (2:1). The extracts were dried under nitrogen and resuspended in isopropanol containing 1% triton X-100. Liver triglyceride and cholesterol content was measured with assay kits.

### Metabolomics

Frozen liver samples were used for global metabolomics analysis performed by Metabolon Inc.. Relative abundance of the metabolites was calculated using area under the curve (AUC). The mean value of the control group was arbitrarily set as “1” in the bar graphs. Detailed method was described previously (43).

### Measurement of NAD^+^ and NADH

Liver tissues or isolated mitochondria were suspended in a mixture of methanol:acetonitrile:water (40:40:20; v/v/v). Formic acid was added to this mixture to a final concentration of 0.1M. the mixture was incubated on ice for 1 hour followed by centrifugation. NAD^+^-d4 was added to an aliquot of the supernatant, which was dried and resuspended in 5 mM ammonium acetate for measurement on a Thermo Scientific Ultimate 3000 UHPLC with a Waters Acquity UPLC HSS T3, 1.8 µm, 2.1 × 150 mm column and Thermo Scientific TSQ Quantis triple quadrupole under negative ionization mode. Quantification was performed against the calibration standards using NAD^+^-d4 as the internal standard.

### Seahorse flux assay of mitochondrial respiration

AML12 cells, a gift from Dr. Yanqiao Zhang (Northeast Ohio Medical University, Rootstown, OH), were cultured in DMEM supplemented with 10% Fetal Bovine Serum (FBS) and insulin-transferrin-selenium (ITS, Cat. #: 41400-045, ThermoFisher Scientific, Waltham, MA). Mito Stress Test was performed on a Seahorse XFe96 Analyzer (Agilent Technologies, CA) following the manufacturer’s user guide for. All mitochondrial respiration rates were automatically calculated by the Seahorse XF Cell Mito Stress Test Report Generator and normalized to the cell number.

### Confocal microscopy

Cells were fixed with 4% paraformaldehyde and permeabilized in 0.1% Triton X-100 in PBS. Cells were blocked with 5% normal goat serum in PBS containing 0.1% Triton X-100 for 1 hour at room temperature. Cells were then incubated overnight at 4°C with a primary antibody in blocking buffer. Cells were then washed with PBS and incubated with an Alexa Fluor 488-conjugated secondary antibody for 1 hour at room temperature. After washing with PBS, coverslips were mounted using a DAPI-containing mounting medium (Cat. #: H-1200, Vector laboratories, Inc. Newark, CA). Fluorescence images were acquired using a Leica SP8 confocal microscope with consistent acquisition settings across samples.

### Real-time PCR

Total liver RNA was isolated with Trizol (Sigma-Aldrich, St. Louis, MO). Oligo dT primer and SuperScript III reverse transcriptase were used in cDNA synthesis (Thermo Fisher Scientific, Grand Island, NY). Real-time PCR was performed with BioRad iQ SYBR Green Supermix on a BioRad CFX384 Real-Time System (Bio-rad, Hercules, CA). Relative mRNA expression was calculated using the comparative CT (Ct) method and expressed as 2 ^−ΔΔCt^ with the control set as 1.

### Western blotting

Protein lysates were prepared in 1XRIPA buffer containing 1% SDS and a cocktail of protease inhibitors and used for SDS-PAGE and immunoblotting.

### Statistics

Statistical analysis was performed using GraphPad Prism 10 software. Unpaired Student’s t-test or two-way ANOVA and post hoc test were used. A p < 0.05 was considered statistically significant.

## Author contributions

L.X., M.N.H., Y.D., H.W., and L.G. performed research; L.X., M.N.H., Y.D., H.W., and T.L. analyzed data; D.S. provided experimental model; T.L. wrote the paper; L.X., M.N.H., D.S., Y.A.C., A.R. reviewed and revised the manuscript. T.L. conceptualized the study, acquired funding, and supervised the project.

## Acknowledgement

This study was supported in part by National Institutes of Health Grants 1R01DK117965 (T.L.) and 1R01 DK134316 (T.L.) and a Harold Hamm Diabetes Center Novel Pilot Grant (T.L.). Histology service provided by the Stephenson Cancer Tissue Pathology Core was supported by the National Institute of General Medical Sciences Grant P30GM154635 and National Cancer Institute Grant P30CA225520 of the National Institutes of Health.

