## Supplementary Figures and Tables for "Hepatic mitochondrial NAD^+^ import modulates aging-associated MASLD susceptibility"

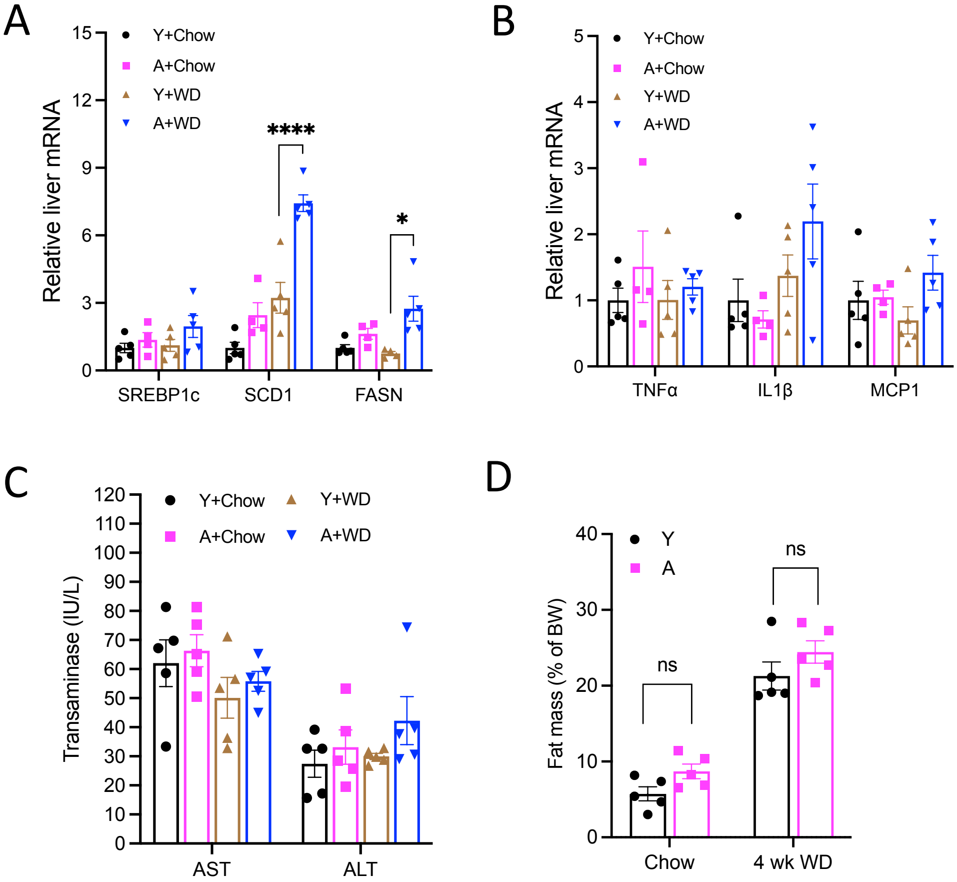


**Supplementary Figure 1. Liver mRNA expression, blood transaminases and fat mass in mice fed Wester Diet for 4 weeks.** Male C57BL/6J mice at 12 weeks of age (Y) and 72 weeks of age (A) were fed chow or Western diet (WD) for 4 weeks. Mice were fasted for 6 hours before tissue collection. **A-B.** Liver mRNA expression. **C.** Blood aspartate aminotransferase (AST) and alanine aminotransferase (ALT). **D.** EchoMRI measurement of body fat mass. All results are expressed as mean ± SEM. n=4-5. Two-way ANOVA for A-D. A $p < 0.05$ was considered statistically significant. “*”, <0.05; “****” <0.0001. ns. Not significant.

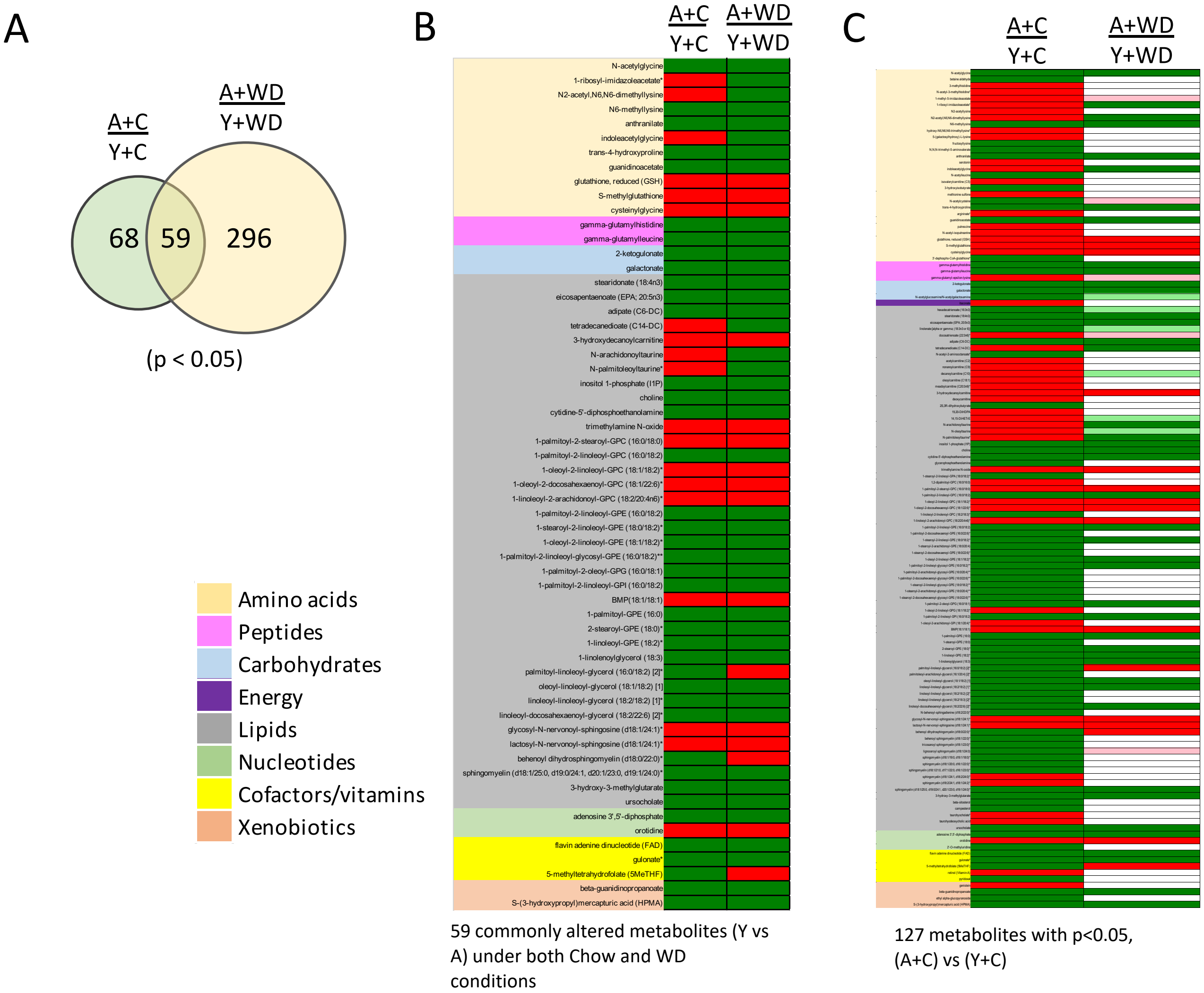



**Supplementary Figure 2. Comparisons of hepatic metabolites between young adult and aged mice.** Male C57BL/6J mice at 12 weeks of age (Y) and 72 weeks of age (A) were fed chow or Western diet (WD) for 4 weeks. Mice were fasted for 6 hours before tissue collection. Liver metabolomics analysis of Y and A mice on chow or WD for 4 weeks. **A.** Venn diagram. Number of significantly altered metabolites between Y and A groups on chow (C) or WD. **B.** Heatmap of 59 significantly altered metabolites in major metabolic pathways between Y and A groups on both chow and WD. **C.** Heatmap of 127 significantly altered metabolites in major metabolic pathways between Y and A groups on chow.

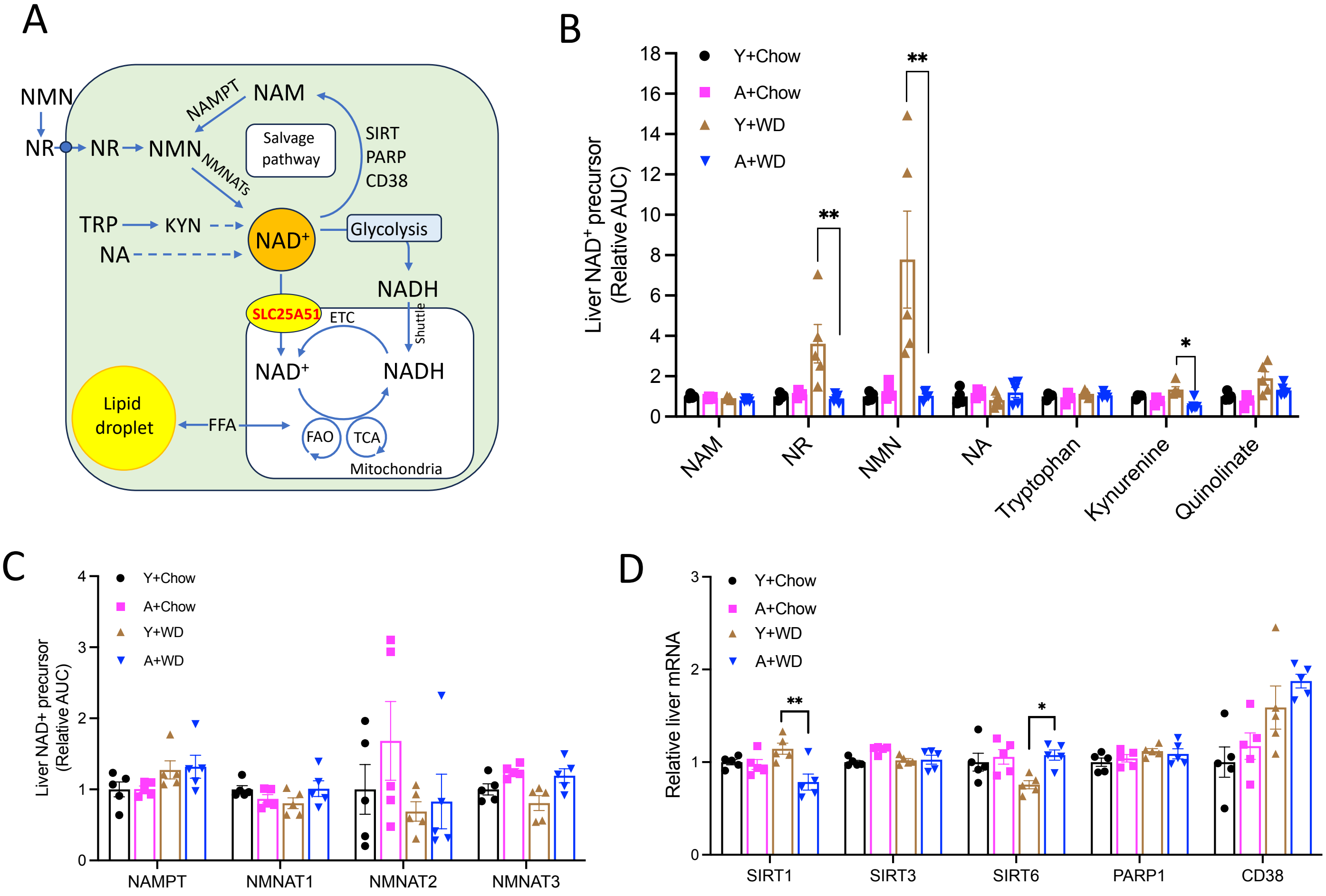


**Supplementary Figure 3. Liver $NAD^+$ metabolism intermediates and gene expression in mice.** Male C57BL/6J mice at 12 weeks of age (Y) and 72 weeks of age (A) were fed chow or Western diet (WD) for 4 weeks. Mice were fasted for 6 hours before tissue collection. n=4-5. **A.** Illustration of major cellular $NAD^+$ metabolic pathways. **B.** Metabolomics detection of liver $NAD^+$ metabolism pathway intermediates. **C-D.** Liver mRNA expression. All results are expressed as mean ± SEM. Two-way ANOVA was used. A $p < 0.05$ was considered statistically significant. “*”, <0.05; “**”, <0.01. NR: nicotinamide riboside; NMN, Nicotinamide mononucleotide; NAM: Nicotinamide; NA: Nicotinic acid; TRP: tryptophan; KYN: kynurenine.

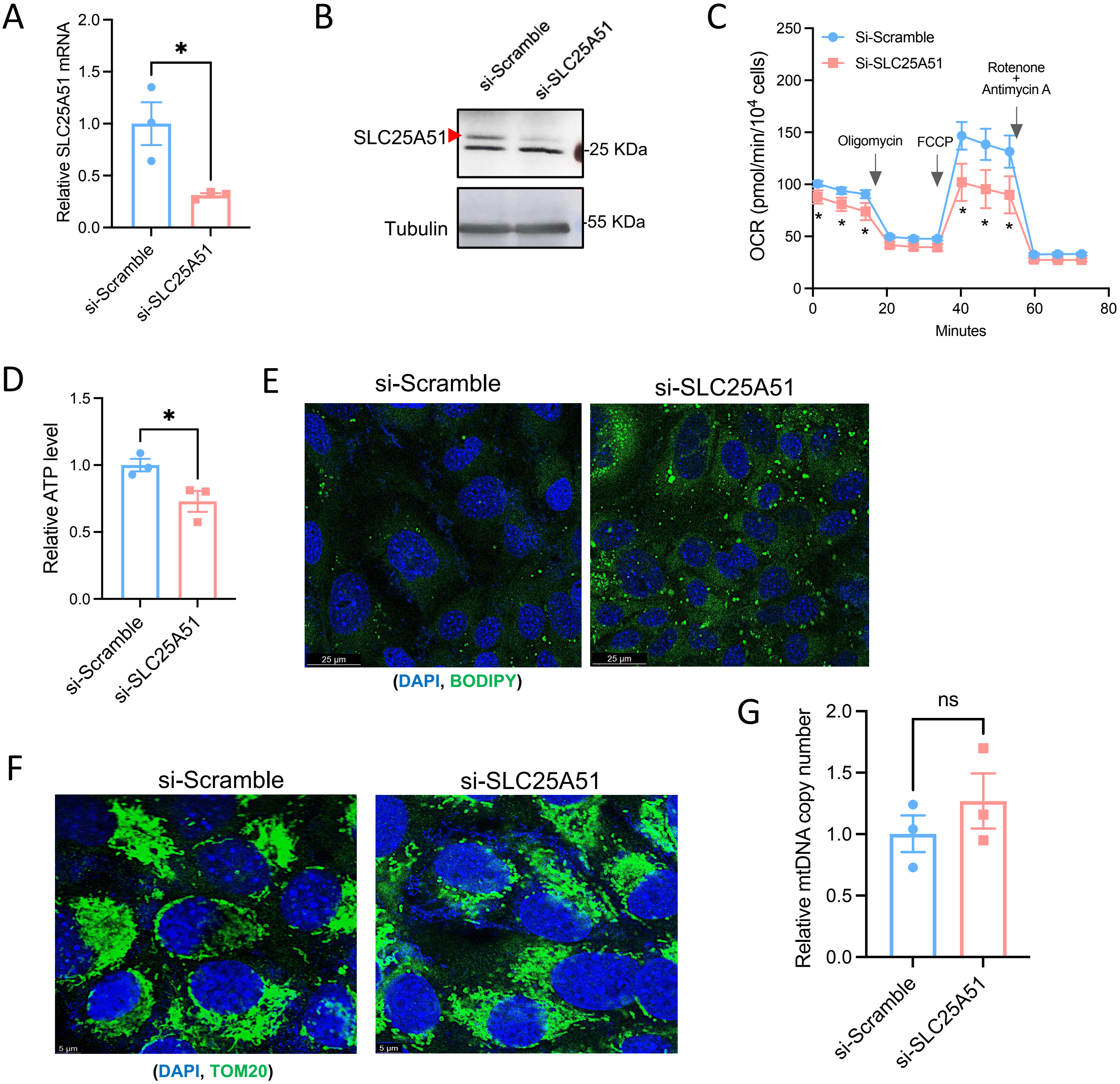


**Supplementary Figure 4. SLC25A51 knockdown reduces mitochondrial respiration in mouse liver AML12 cells.** AML12 cells were transfected with siScramble or si-SLC25A51 for 24 hours. **A-B.** SLC25A51 mRNA and protein. **C.** Seahorse flux mitochondrial stress test. **D**. Total cellular ATP content. **E.** Representative confocal images of BODIPY stain. Scale bar = 25 µm. **F.** Representative confocal images of TOM20 stain. Scale bar = 5 µm. **G.** Quantification of mitochondrial DNA copy numbers. All results are expressed as mean ± SEM. Unpaired t-test was used. A $p < 0.05$ was considered statistically significant. “*”, <0.05. ns. Not significant. All experiments were independently repeated at least 2 times with similar results.

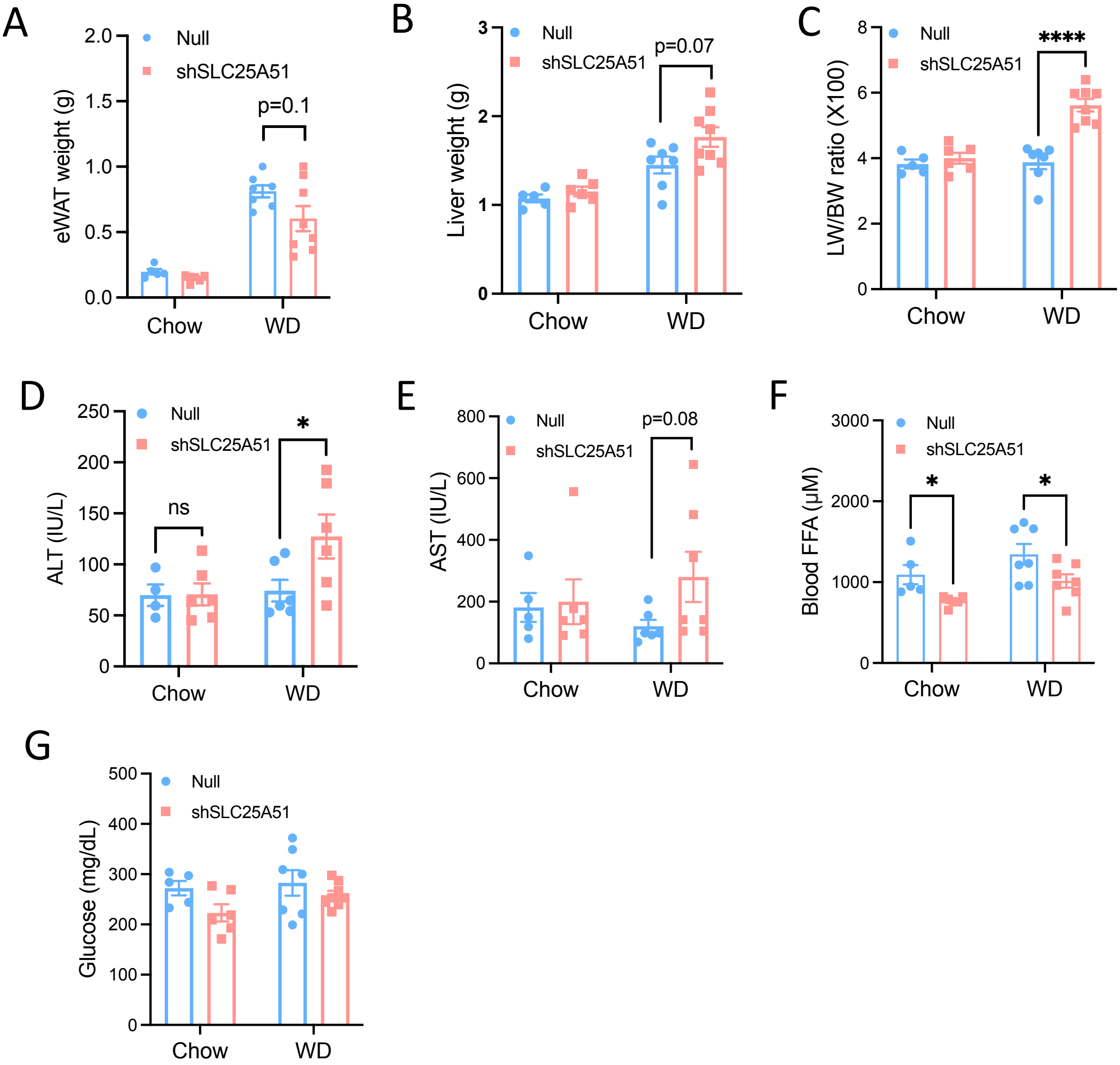


**Supplementary Figure 5. Effects of liver SLC25A51 knockdown in young adult mice.** Male C57BL/6J mice at 10 weeks of age were injected with AAV-Null or AAV-shSLC25A51 via tail vein. One week later, mice were fed chow or WD for 4 weeks and tissues were collected after 6 h fasting. N=4-8. **A.** Epididymal white adipose tissue (eWAT) weight. **B.** Liver weight. **C.** Liver weight (LW) to body weight (BW) ratio. **D-E.** Alanine aminotransferase (ALT) and aspartate aminotransferase (AST). **F.** Blood free fatty acids (FFA). **G.** Blood glucose. All results are expressed as mean ± SEM. Two-way ANOVA was used. A $p < 0.05$ was considered statistically significant. “*”, <0.05; “****” <0.0001.

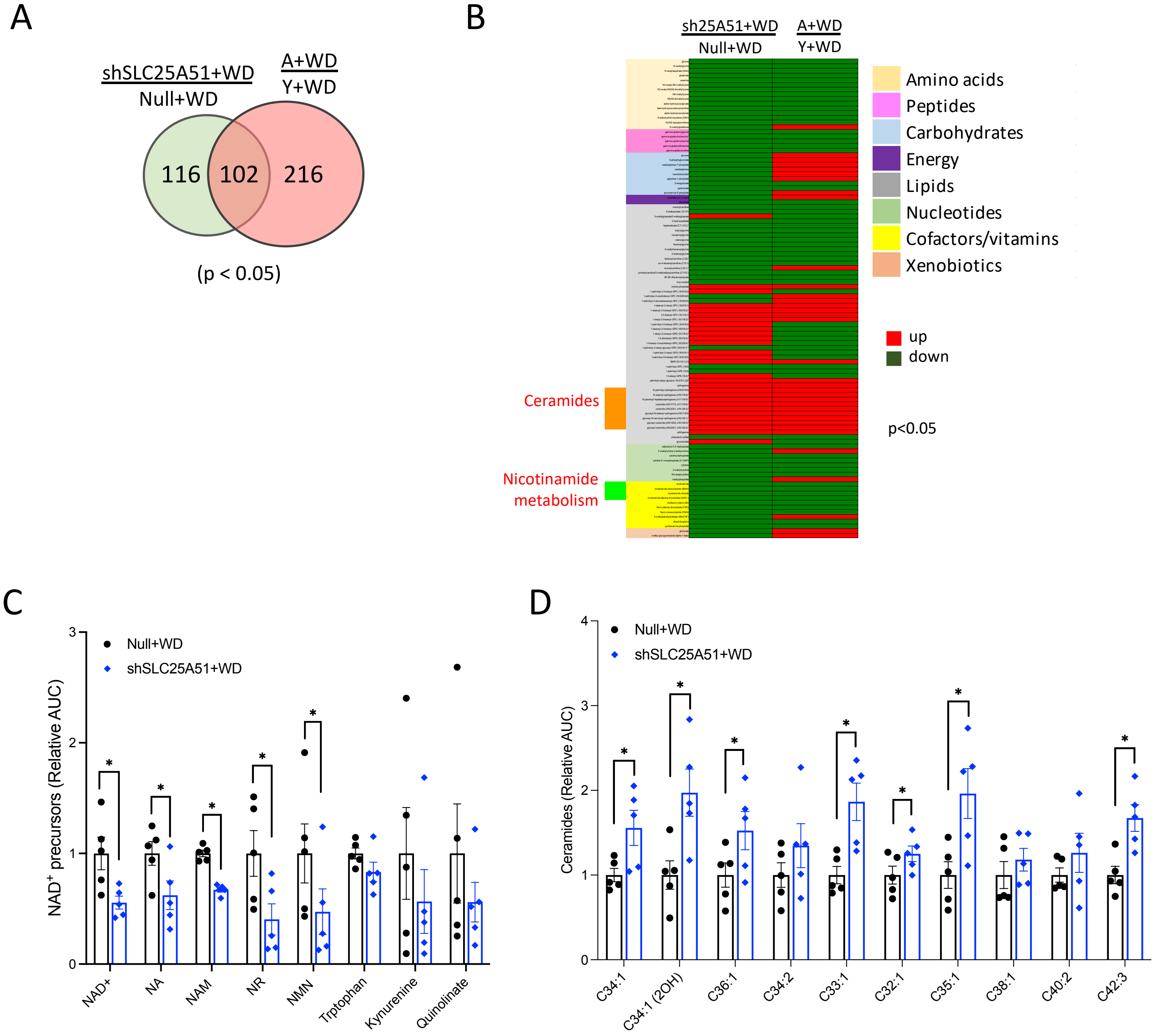


**Supplementary Figure 6. Liver SLC25A51 knockdown decreases $NAD^+$ synthesis pathway intermediates and increases ceramides in mice.** Male C57BL/6J mice at 10 weeks of age were injected with AAV-Null or AAV-shSLC25A51 via tail vein. One week later, mice were fed WD for 4 weeks and tissues were collected after 6 h fasting. n=5. Liver metabolomics was performed. **A.** Venn diagram showing the number of common and unique metabolites that are significantly altered in shSLC25A51 livers (vs. Null) and aged mouse livers (vs. young adult livers) after 4 weeks WD. **B.** Heatmap showing the 102 metabolites depicted in Venn diagram. **C-D.** Metabolomics detection of liver $NAD^+$ metabolism intermediates and ceramides. NR: nicotinamide riboside; NMN, Nicotinamide mononucleotide; NAM: Nicotinamide; NA: Nicotinic acid. All results are expressed as mean ± SEM. Unpaired t-test was used. A $p < 0.05$ was considered statistically significant. “*”, <0.05.

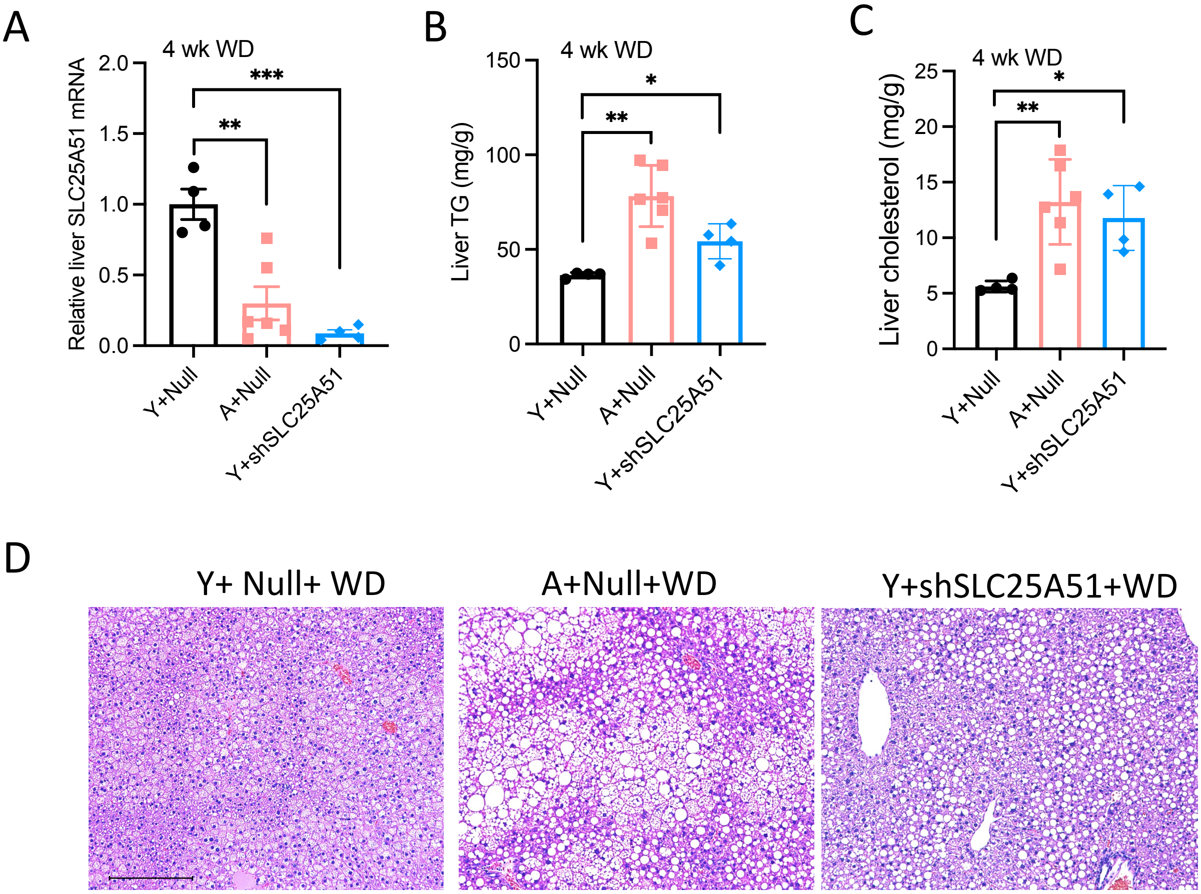


**Supplementary Figure 7. Aging and liver SLC25A51 knockdown in C57BL/6N mice promotes MASLD.** Male 12-wk old (Y) and 72-wk old C57BL/6N (A) mice were injected with AAV-Null or AAV-shSLC25A51 via tail vein as indicated and all mice were then fed WD for 4 weeks. Mice were fasted for 6 hours and tissues were collected for analysis. n=4-6. **A.** Liver mRNA. **B.** Liver triglycerides (TG). **C.** Liver total cholesterol. **D.** Representative images of liver H&E stain. Scale bar = 250 μm. All results are expressed as mean ± SEM. A $p < 0.05$ was considered statistically significant. “*”, <0.05; “**”, <0.01; “***”, <0.001.

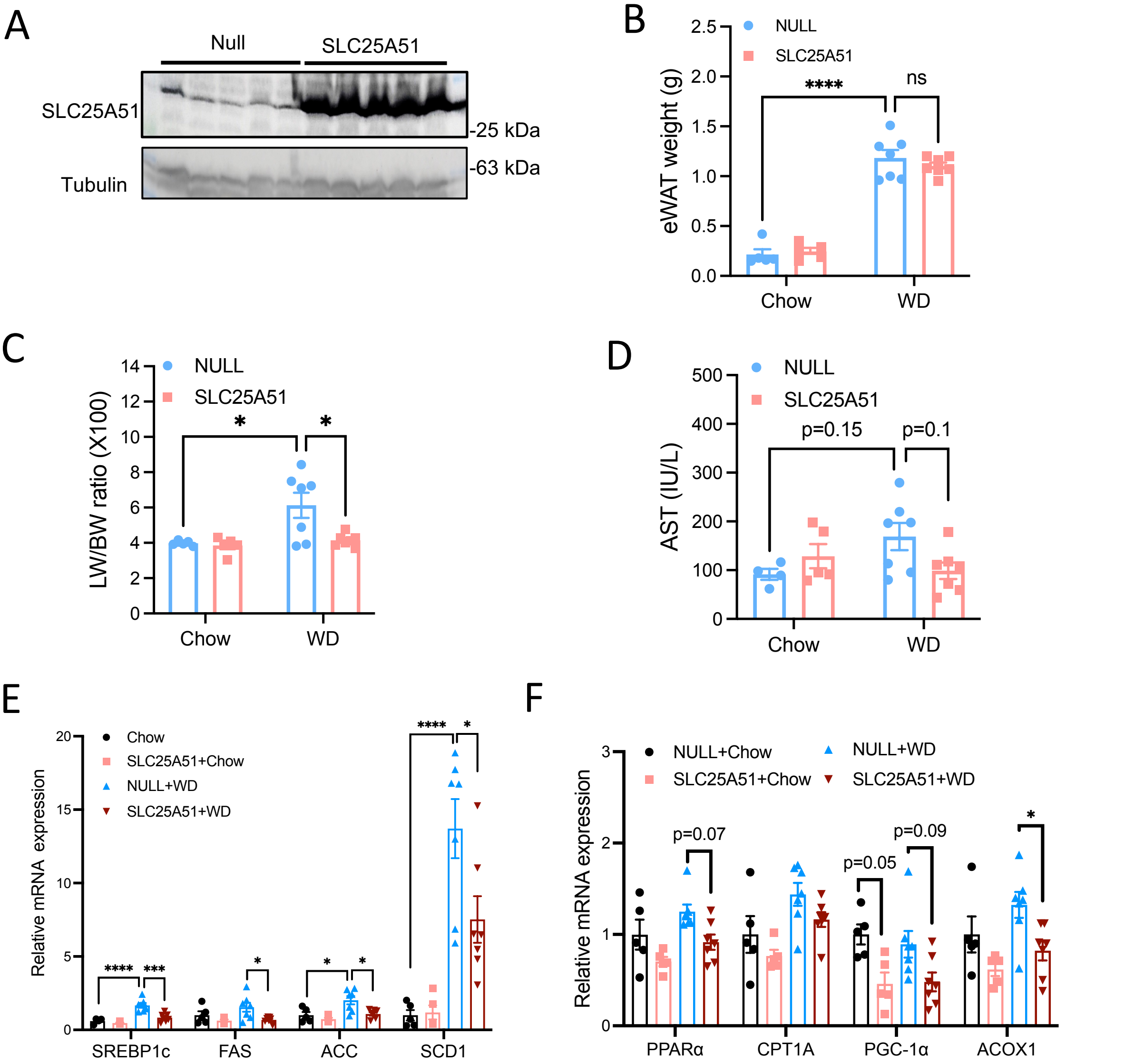


**Supplementary Figure 8. Hepatocyte SLC25A51 overexpression attenuates liver steatosis in mice.** Male 10 weeks old C57BL/6J mice were injected with AAV-TBG-Null or AAV-TBG-SLC25A51 via tail vein. One week later, mice were fed chow or WD for 8 weeks. Mice were fasted for 6 hours before tissue collection. n=5-7. **A.** Liver SLC25A51 protein. **B.** Epidydimal white adipose tissue (eWAT) weight. **C.** Liver weight (LW) to body weight (BW) ratio. **D.** Blood aspartate aminotransferase (AST). **E-F.** Liver mRNA expression. All results are expressed as mean ± SEM. Two-way ANOVA was used. A $p < 0.05$ was considered statistically significant. “*”, $<0.05$; “***”, $<0.001$; “****”, $<0.0001$.

### Supplementary Table 1. Experimental reagents

| Reagent | Vendor Information |
| --- | --- |
| Nicotinamide riboside (Cat#: HY-123033A) | MedChemExpress (Monmouth Junction, NJ) |
| Insulin (Novolin, Cat#: NDC 0169-1833-11) | Novo Nordisk, Inc. (Plainsboro Township, NJ) |
| Antibodies against F4/80 (Cat#70076S) | Cell Signaling Technology, Inc. (Danvers, MA) |
| Antibodies against Tubulin (Cat#: ab6046);<br>Antibodies against Actin (Cat#: ab3280) | Abcam (Cambridge, MA) |
| Goat anti-rabbit Alexa Fluor 488 $2^{nd}$ antibody (Cat#: A-11008) | Invitrogen (Carlsbad, CA) |
| Antibodies against TOM20 (Cat. #: 11802-1-AP) | Proteintech Group, Inc. (Rosemont, IL) |
| HR Series NEFA-HR(2) assay kit (Cat#: 995-34791 and 997-34893) | FUJIFILM Wako Pure Chemical Corporation. (Osaka, Japan) |
| MitoCheck® Mitochondria (Tissue) Isolation Kit (Cat#: 701010) | Cayman Chemical (Ann Arbor, MI) |
| Alanine aminotransferase (ALT) assay kit; aspartate aminotransferase (AST) assay kit;<br>total triglyceride assay kit; total cholesterol assay kit | Pointe Scientific, Inc. (Canton, MI) |
| Lipofectamine RNAiMAX reagent | ThermoFisher Scientific (Waltham, MA) |
| CellTiter-Glo® 2.0 Assay (Cat#: G9248) for ATP measurement | Promega Corporation (Madison, WI) |
| Absolute Mouse Mitochondrial DNA Copy Number Quantification qPCR Assay Kit (Cat#: M8948) | ScienCell Research Laboratories (Carlsbad, CA) |
| Antibody against SLC25A51 (Cat#: AB237054) (discontinued) | Abcam (Cambridge, MA) |
| Antibody against SLC25A51 (Cat#: LS-C379741) | LifeSpan BioSciences, Inc. (Seattle, WA) |
| siGENOME SMARTpool siSLC25A51 (Cat#: L-050309-01-0020); siControl (Scramble) (Cat#: D-001810-10-20) | Horizon Discovery (Lafayette, CO) |
